# Blocking oncogenic protein synthesis creates an adaptive dependency on mitotic translation

**DOI:** 10.64898/2026.12.10.773067

**Authors:** Joanna R. Kovalski, Lara Basseres Novais, Göksu Sarioglu, Timothy Kao, Stephen T. Worland, Krishna Rajalingam, Davide Ruggero

## Abstract

Targeting translation factors that selectively support oncogenic programs is an attractive anticancer strategy. Yet not all tumors respond, and the mechanisms of resistance remain poorly understood. We asked how cancer cells preserve their fitness when selective translation initiation is blocked and whether this adaptation can be exploited therapeutically. We addressed this question in colorectal cancer (CRC), the second leading cause of cancer death in the United States, which shows limited response to zotatifin, a clinical-stage inhibitor of the RNA helicase eIF4A. eIF4A promotes translation of oncogenic drivers bearing polypurine sequences and structured 5′ untranslated regions (5′UTRs) by unwinding RNA structures and facilitating translation initiation. We conducted a genome-wide CRISPR interference screen in zotatifin-treated CRC cells and identified genes required for survival under eIF4A inhibition, spanning transcription, endomembrane trafficking, and most strongly mitosis. Among the top sensitizing hits was Cyclin B1, the activating subunit of the master mitotic kinase CDK1. Disrupting Cyclin B1 or CDK1 in combination with zotatifin enhanced cell death across CRC lines, and combined CDK1 and eIF4A inhibition reduced tumor growth in mice. Cyclin B1 protein was also elevated in tumors from zotatifin-treated patients, supporting clinical relevance. Despite eIF4A inhibition, *CCNB1* translation was selectively maintained, due in part to fewer polypurine motifs in its 5′UTR. Mechanistically, during zotatifin treatment, CDK1-Cyclin B1 activity sustains phosphorylation of DENR, a non-canonical initiation factor, thereby supporting translation of mitotic transcripts and CRC cell viability. Together, these findings reveal a mitotic translation program that enables adaptation to eIF4A inhibition and exposes actionable therapeutic vulnerabilities.

## INTRODUCTION

Selective translation has emerged as a therapeutic vulnerability in cancer because tumor cells depend on specialized translation factors to sustain oncogenic protein expression programs. However, the mechanisms that allow tumors to withstand inhibition of these factors remain poorly defined. This challenge is particularly relevant in colorectal cancer (CRC), the second leading cause of cancer death in the United States (*1*), where patients with advanced disease still lack durable treatment options (*2*, *3*). In CRC, oncogenic pathways, including WNT, RAS/RAF/MAPK, MYC, and PI3K, converge on translation factors to selectively produce proteins that promote proliferation and survival (*4*, *5*). This translational rewiring helps cancer cells adapt to and survive multiple stresses, including therapeutic pressure (*6*). By rapidly remodeling the proteome without corresponding transcriptional changes, selective mRNA translation can decouple mRNA abundance from protein output, enabling faster adaptation. In fact, RNA abundance only explains about 22% of protein levels in human CRC tumors (*7*). Therefore, transcript-based measurements alone cannot fully account for tumor behavior or treatment response. This discordance underscores the role of translational control in shaping the tumor proteome and as a source of therapeutically actionable dependencies. Many oncogenic mRNAs are themselves selectively translated to achieve the protein dosage required for tumorigenesis (*5*). Cancer cells thus become reliant on reprogrammed translational activity, an addiction that distinguishes them from non-transformed cells and that can be therapeutically exploited (*8*).

The selectivity of oncogenic translation programs is encoded by RNA sequence and structural elements within 5′ untranslated regions (5′UTRs), which recruit specific RNA-binding proteins and components of the translation machinery (*5*, *9*). Among these post-transcriptional regulators, the pro-oncogenic RNA helicase eIF4A acts downstream of multiple oncogenic pathways, including mTOR and PI3K signaling (*6*). eIF4A is required to unwind RNA structures and permit efficient translation initiation of highly structured mRNAs, including those encoding oncogenic drivers such as MYC and Cyclin D1 (*CCND1*) (*4*, *10*). Because eIF4A functions as a shared downstream effector of multiple oncogenic signals, targeting eIF4A may suppress a common translational output rather than a single upstream pathway, thereby limiting resistance through pathway redundancy or compensatory signaling. Whether this strategy can provide durable therapeutic benefit, however, depends on the adaptive mechanisms cancer cells engage in response to eIF4A inhibition.

Zotatifin is a potent, selective, clinical-stage inhibitor that locks eIF4A onto specific mRNA sequences, sequestering it from productive translation initiation and suppressing synthesis of oncogenic proteins (*11*, *12*). Zotatifin has shown activity across multiple solid tumor types and has been well tolerated in early-phase clinical trials (NCT04092673; NCT05101564) (*11–13*). Yet single-agent responses have been limited, and clinical development has shifted toward combination regimens (NCT07783659). This raises a central question: how do cancer cells preserve the translation programs required for survival when eIF4A is inhibited? We reasoned that the mechanisms enabling this adaptation would expose targetable dependencies and provide a rational basis for combination therapy.

We find that CRC cells continue to grow despite zotatifin treatment. To uncover the dependencies that permit this survival, we performed a genome-wide CRISPR interference screen in zotatifin-treated CRC cells. We discover that genes required for fitness during eIF4A inhibition span multiple cellular processes and are unexpectedly enriched for mitotic regulators, with Cyclin B1 (*CCNB1*) among the strongest sensitizing hits. We show that Cyclin B1 and its partner kinase CDK1 support CRC cell viability during zotatifin treatment and that *CCNB1* translation is maintained through sequences in its 5′UTR despite eIF4A inhibition. Mechanistically, CDK1-Cyclin B1 activity sustains phosphorylation of the non-canonical initiation factor DENR, which supports continued translation of mitotic mRNAs. These findings define a mitotic translation program that enables adaptation when eIF4A is inhibited. Targeting this program alongside zotatifin reveals new rational combination therapies and establishes post-transcriptional control as a therapeutic frontier in CRC.

## RESULTS

### Genome-wide CRISPRi screen identifies zotatifin-sensitizing genes in CRC

Zotatifin inhibits tumor growth as a single agent in certain tumor types in vivo (*12–15*), but we observed no significant reduction in colon cancer tumorigenesis with zotatifin treatment (**Fig. S1A**). These data indicate that the CRC cells are able to adapt to zotatifin treatment. Therefore, CRC provides a clinically relevant context for defining how cancer cells preserve the translation programs required for survival when eIF4A is inhibited.

To identify vulnerabilities induced by eIF4A inhibition with zotatifin, we performed a genome-wide CRISPRi screen (**Fig. 1A**). We engineered DLD-1 human colorectal adenocarcinoma cells to stably express catalytically inactive Cas9 (dCas9) fused to the Krüppel-associated box (KRAB) transcriptional repressor domain, referred to as CRISPRi. CRISPRi represses transcription to reduce mRNA and protein levels in a way that models pharmacologic inhibition and allows essential genes to be assayed at knockdown levels that preserve viability (*16*, *17*). To mimic the pulsed dosing of zotatifin in patients and mouse models, we tested the impact on cell viability of 24-hour treatment with a range of zotatifin concentrations (**Fig. S1B**). A 20 nM treatment reduced cell viability by 40% after one week of outgrowth, which we reasoned would provide a sufficient window to detect genes that modulate cell response to therapy. We transduced the DLD-1 CRISPRi-expressing cells with a genome-wide sgRNA library containing five sgRNAs per gene, treated the cells with 20 nM zotatifin or DMSO control for 24 hours, and sequenced sgRNA abundance after seven days of outgrowth alongside a pre-treatment population (T_0_).

**Figure 1.**
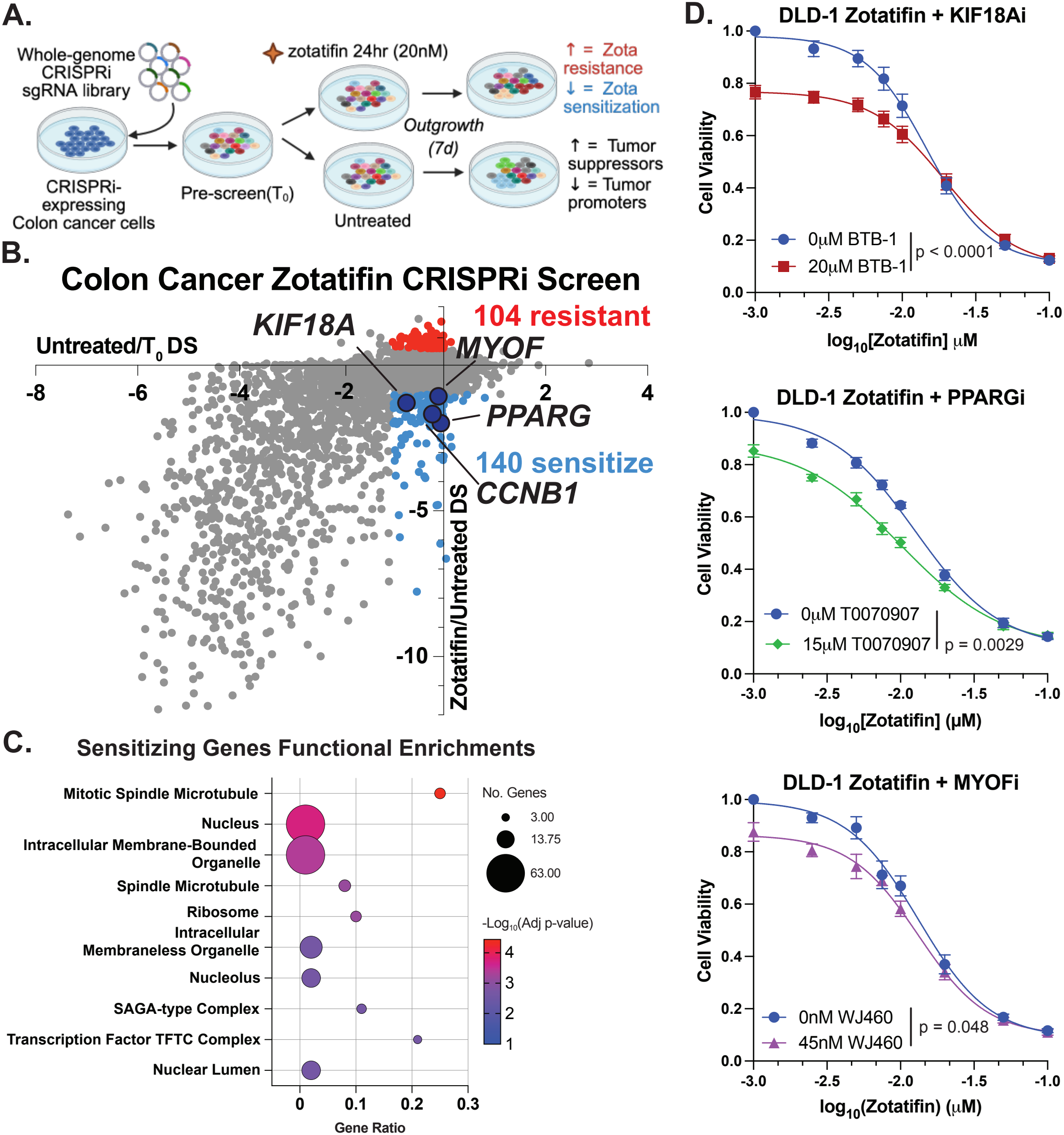
A genome-wide CRISPRi screen reveals therapeutically targetable vulnerabilities with zotatifin treatment. **(A)** Schematic of the whole-genome CRISPRi screen with zotatifin in DLD-1 colorectal cancer cell line. Created in BioRender. Kovalski, J. (2026). **(B)** Whole-genome CRISPRi screen to identify genes that sensitize or cause resistance to zotatifin in DLD-1 cells. DS = average phenotype score × [−log10(Mann–Whitney P value, two-sided)]. DS of DMSO/T0 > −1.0 & Zotatifin/DMSO < −1.0 (sensitizers). DS of DMSO/T0 > −1.0 & Zotatifin/DMSO > 0.5 (resistance). **(C)** Gene ontology cellular component enrichment for the genes that sensitize DLD-1 cells to zotatifin. Gene ratio is the fraction of genes identified within the gene ontology term. Fisher’s exact test with Bonferroni correction. **(D)** Cell viability of DLD-1 treated with combinations of zotatifin and small-molecule inhibitors of sensitizer genes from the CRISPRi screen for 72 hours. Data are mean ± SEM; BTB-1 n=9, T0070907 n=4, WJ460 n=6. Paired two-tailed t-test of area under the curve (AUC) values.

To distinguish zotatifin-specific impact from baseline fitness effects, we first compared sgRNA abundance between the pre-treatment sample and DMSO-treated cells. We excluded genes whose depletion significantly altered CRC cell viability in the absence of drug. To determine which genes enhance sensitivity to zotatifin, we identified sgRNAs significantly depleted in the zotatifin-treated sample relative to DMSO control, revealing 140 candidate genes (**Fig. 1B**). These genes were enriched for mitotic regulators, transcriptional machinery, and endomembrane trafficking factors (**Fig. 1C**). To determine which genes diminish the effect of zotatifin when lost, we next evaluated the sgRNAs that were enriched in the zotatifin-treated sample compared to control. This analysis identified 104 candidate genes, which were not significantly enriched for specific functional categories (**Figs. 1B and S1C**).

We next asked whether the sensitizing genes identified in our screen could nominate new drug combinations. To focus our search space, we restricted the candidate sensitizing genes to those with an available small-molecule inhibitor. We prioritized compounds with demonstrated in vivo activity or a clear path to in vivo optimization. From these, we selected targetable genes spanning distinct functional classes among the enriched terms, since coordinated adaptation to eIF4A inhibition may engage more than one cellular process. *KIF18A*, *PPARG*, and *MYOF* represent mitotic, nuclear, and membrane-associated functions, respectively. Testing these three targets allowed us to ask whether each class was pharmacologically actionable. *KIF18A* encodes a mitotic kinesin that drives tumorigenesis in cancers with chromosomal instability and can be inhibited with BTB-1 (*18*, *19*). *PPARG* encodes the PPAR-γ transcription factor, a key regulator of cellular metabolism that can be antagonized with T0070907 (*20*, *21*). *MYOF* encodes Myoferlin, which participates in endocytic membrane regulation including the recycling of receptor tyrosine kinases, and can be targeted with WJ460 (*22*, *23*). Treatment with these small-molecule inhibitors of KIF18A, PPAR-γ, or Myoferlin increased the efficacy of zotatifin in DLD-1 cells and in two additional CRC cell lines, LoVo and HCT116 (**Figs. 1D and S1D, E**). Together, these data demonstrate that dependencies across each functional class identified by our CRISPRi screen can be targeted pharmacologically to improve the response to zotatifin in CRC cells.

### CDK1-Cyclin B1 is a targetable vulnerability in zotatifin-treated CRC

Among the sensitizing genes, mitotic regulators were the most strongly enriched class (**Fig. 1C**). This was unexpected, since the cell cycle effects of eIF4A inhibition have been attributed largely to suppression of *CCND1* (Cyclin D1) translation and G1 arrest (*14*). Cell cycle profiling of DLD-1 cells nonetheless showed no change in the distribution across G1, S, and G2/M with zotatifin treatment (**Figs. S2A, B**). Therefore, we hypothesized that mitotic factors sustain cell cycle progression and CRC cell fitness during eIF4A inhibition, and that these factors represent a targetable dependency.

Cyclins bind and activate their partner cyclin-dependent kinases (CDKs) to drive progression through each phase of the cell cycle (*24*) (**Fig. 2A**). The protein levels of cyclins are tightly regulated throughout the cell cycle. Because mitotic progression depends on specific cyclin-CDK complexes, we examined how each cyclin scored in our screen. *CCNB1* (Cyclin B1) was the only cyclin whose depletion strongly sensitized DLD-1 cells to zotatifin without affecting baseline cell growth (**Fig. 2B**). It also ranked among the top druggable sensitizing genes in the screen (**Fig. 1B**). *CCNB1* mRNA and protein levels are significantly increased in colon cancer tissue compared to healthy colon (**Figs. S2C, D**). These human data suggest that colorectal tumors sustain elevated Cyclin B1. Cyclin B1 is an attractive target because it partners with CDK1 to form the master mitotic kinase complex. We reasoned that inhibiting this complex would disable a central node of adaptation to zotatifin.

**Figure 2.**
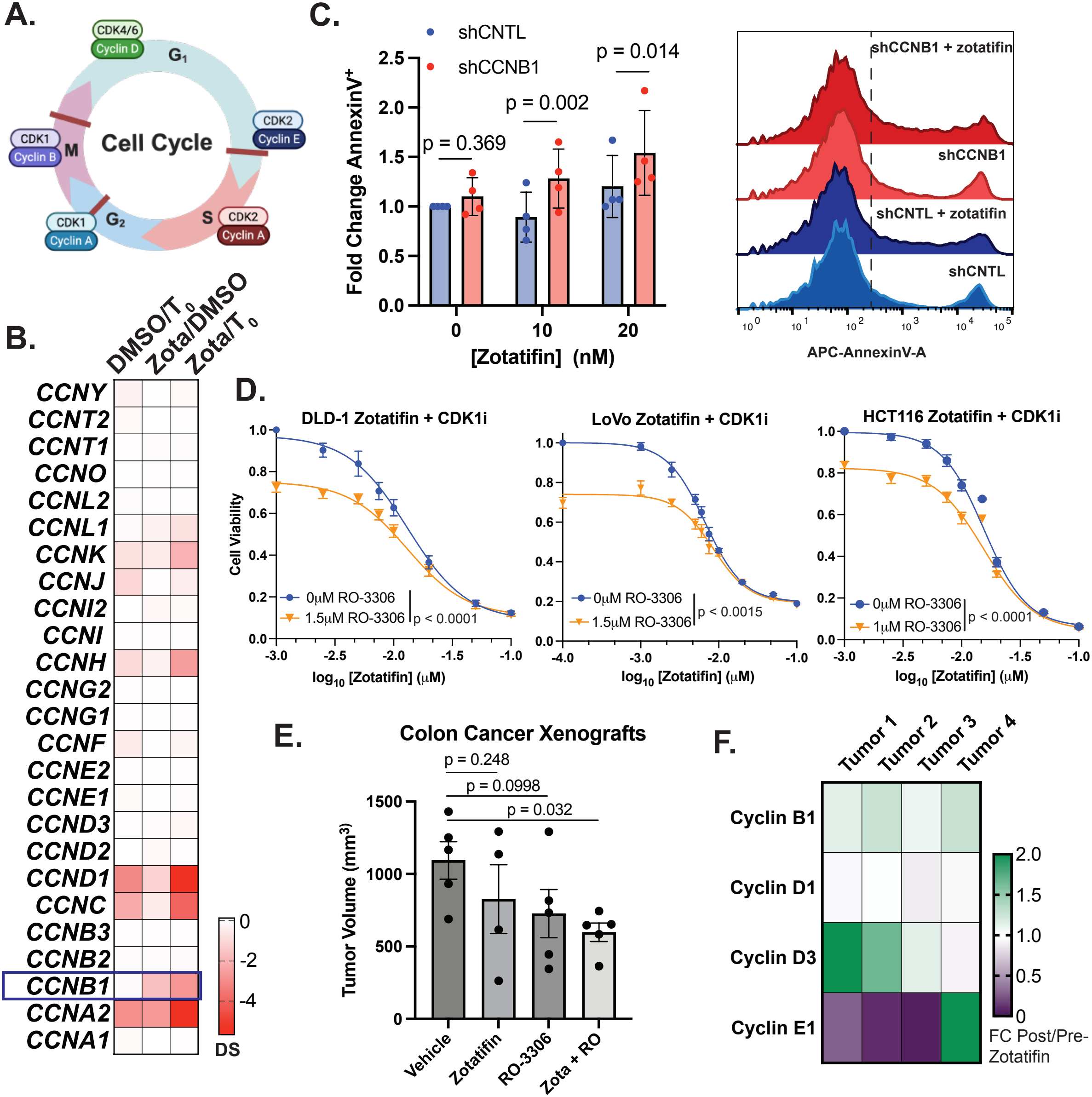
Inhibition of Cyclin B1 sensitizes CRC cells and tumors to zotatifin treatment. **(A)** Schematic showing the Cyclin-CDK complexes that act at each phase of the cell cycle. Created in BioRender. Kovalski, J. (2026). **(B)** CRISPRi DS scores for all cyclin genes. *CCNB1* (Cyclin B1) highlighted in the blue box. **(C)** Flow cytometry Annexin V apoptosis quantification (left) and example histogram (right) of DLD-1 cells with short-hairpin RNA (shRNA) control (shCNTL) or shRNA targeting *CCNB1* (shCCNB1) with and without zotatifin. Quantification is percent Annexin V fold change relative to shCNTL with 0nM zotatifin. n=4; paired t-test. Histograms are normalized to mode. **(D)** Cell viability of CRC cell lines treated with zotatifin and CDK1 inhibitor RO-3306 for 72 hours. DLD-1 n=7, LoVo n=4, HCT-116 n=11; paired t-test of area under the curve (AUC) values. **(E)** Tumor volumes of xenografts of DLD-1 colon cancer cells for mice dosed with vehicle, zotatifin (0.3 mg/kg), RO-3306 (4mg/kg) or combination of zotatifin and RO-3306 at 21 days from treatment start; n = 4-5 mice per group; ordinary one-way ANOVA with uncorrected Fisher’s LSD. **(F)** Normalized fold change (FC) of cyclin proteins detected via reverse phase protein array before and after zotatifin treatment. Tumor 1 is melanoma, Tumors 2 & 3 are breast, and Tumor 4 is non-small cell lung cancer. Data in (C) are mean ± SD; Data in (D) and (E) are ± SEM.

First, we determined whether genetic depletion of *CCNB1* sensitizes CRC cells to zotatifin treatment. Depleting Cyclin B1 with inducible shRNAs increased the Annexin V-positive population in zotatifin-treated DLD-1 cells (**Figs. 2C and S2E**). Loss of Cyclin B1 therefore enhances zotatifin-induced apoptosis in a dose-dependent manner. We next sought to inhibit Cyclin B1 function pharmacologically through its cognate kinase CDK1. Importantly, CDK1 protein levels were maintained during zotatifin treatment, allowing Cyclin B1 to continue to act through its canonical partner (**Fig. S2F)**. RO-3306 is a selective CDK1 inhibitor (CDK1i) (*25*) that, in combination with zotatifin, reduced the viability of a panel of CRC cell lines (**Fig. 2D**).

Given the lack of zotatifin efficacy against in vivo CRC tumorigenesis (**Fig. S1A**), we next tested the CDK1i and zotatifin combination in the DLD-1 tumor model. Only the combination treatment of zotatifin and RO-3306 significantly reduced the tumor volume (**Fig. 2E**). To assess the clinical relevance of these findings, we examined cyclin protein expression in reverse phase protein array (RPPA) data from four matched tumor biopsies collected before and after zotatifin treatment. Although none of these tumors were colorectal, all four displayed an increase in Cyclin B1 protein, and most showed the expected decrease in Cyclin D1 (**Fig. 2F**). Together, these data support CDK1-Cyclin B1 as a clinically relevant vulnerability that can be targeted in combination with zotatifin.

### 5’UTR features maintain *CCNB1* translation during eIF4A inhibition

We next sought to identify the mechanism by which CRC cells become dependent on Cyclin B1 upon eIF4A inhibition, hypothesizing that this may result from selective translational rewiring. To examine how zotatifin treatment impacts the translation of specific cell cycle mRNAs, we employed the gold-standard sucrose gradient fractionation method for polysome profiling. In this assay, the translation efficiency of a selected mRNA can be analyzed based on association with untranslated (free mRNA), low translation (low polysomes), or high translation (high polysomes) fractions (**Fig. S3A**). We first tested whether zotatifin treatment decreased *CCND1* mRNA translation efficiency in CRC cells. Zotatifin shifted *CCND1* mRNA from the high to low translation fractions, without affecting the translation of the control *GAPDH* mRNA (**Figs. 3A and S3B**), resulting in decreased Cyclin D1 protein levels but not total *CCND1* mRNA levels (**Figs. 3B and S3C**). Strikingly, *CCNB1* mRNA translation and overall RNA levels did not change in cells treated with zotatifin (**Figs. 3C, D and S3D**). At the protein level, Cyclin B1 expression was maintained (**Figs. 3D and S3C**).

**Figure 3.**
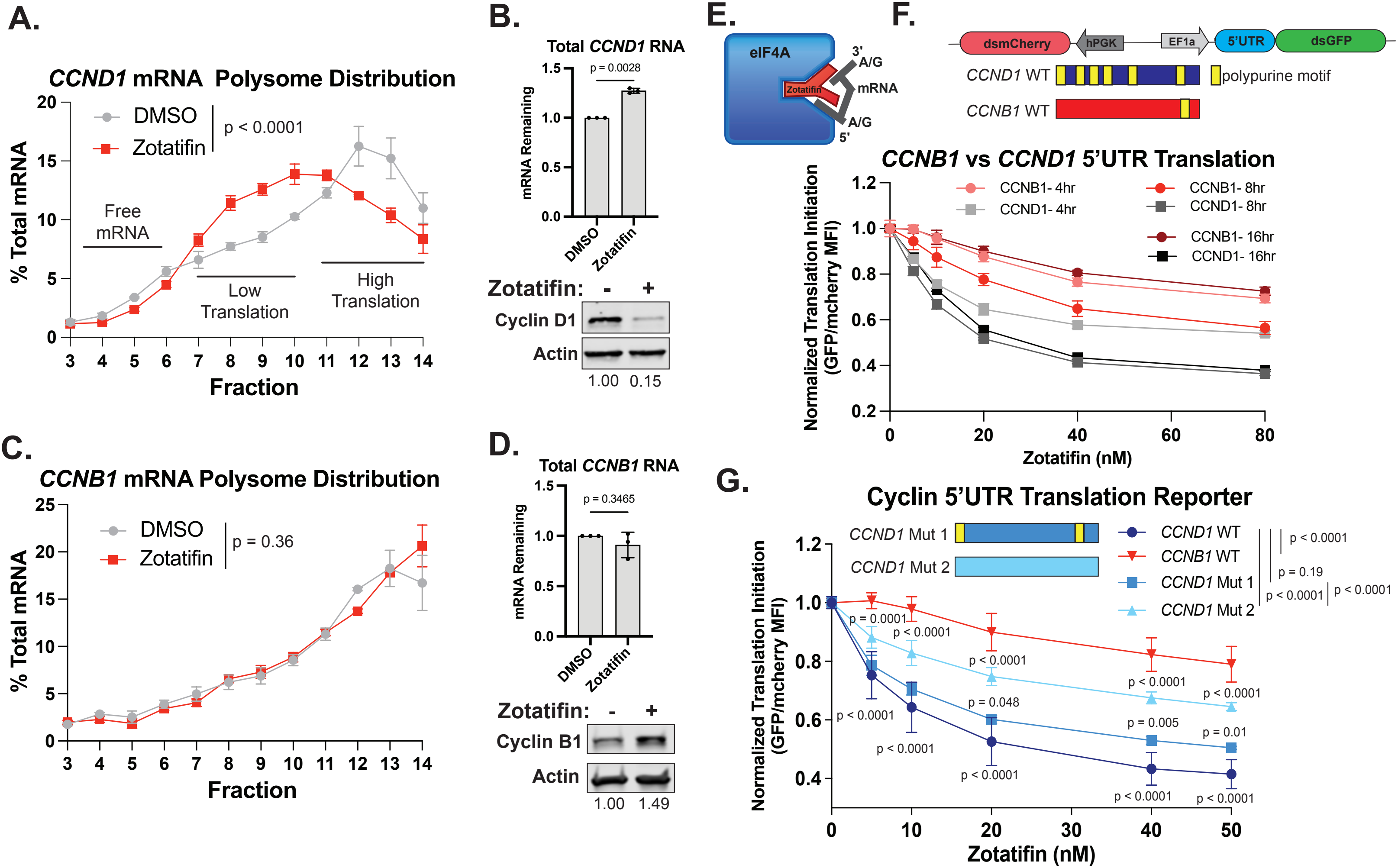
*CCNB1* translation is maintained during zotatifin treatment, unlike *CCND1*, through its 5’UTR. (A, **C)** *CCND1* and *CCNB1* mRNA polysome distribution, determined through qPCR analysis, following 10–50% sucrose gradient fractionation of DLD-1 cells untreated (DMSO) or 48 hours of zotatifin treatment (10nM). Data are the mean ± SEM; n = 3. **(B, D)** Total RNA quantification and representative protein levels and quantification of polysome samples in (A,C). Data are the mean ± SD. **(E)** Schematic of zotatifin mechanism of action, clamping eIF4A to purine (A/G) RNA bases. **(F)** Top: Schematic of the 5’ untranslated region (UTR) fluorescent reporter system and polypurine motif instances in CCND1 and CCNB1 5’UTRs, identified using the motif position weight matrix from (*27*). ds, destabilized. Bottom: GFP to mCherry ratio indicating selective translation initiation downstream of indicated 5’UTR sequence at different time points (4, 8 and 16hrs) and concentrations of zotatifin. MFI (median fluorescent intensity); n=4. P < 0.0001 for all *CCND1* versus *CCNB1* comparisons. **(G)** Translation initiation reporter GFP/mCherry ratio at 16 hours of zotatifin treatment comparing *CCNB1* wild-type, *CCND1* wild-type and two mutant *CCND1* 5’UTRs where purines have been mutated to pyrimidines in polypurine motifs n=6-12. Data in (F) and (G) are mean ± SD. 2-way ANOVA for overall p-values in (A), (C), (F) and (G). Individual points in (G) Šídák’s multiple comparison test compared to wild-type *CCND1*.

As zotatifin clamps the eIF4A helicase onto polypurine motifs principally in the mRNA 5’UTR (*13*) (**Fig. 3E**), we hypothesized that the differential translation of *CCND1* and *CCNB1* may be due to differences in 5’UTR RNA sequence content. First, we tested whether the 5’UTR sequences alone were sufficient to confer differential sensitivity to translation inhibition with zotatifin. We placed the *CCND1* and *CCNB1* 5’UTRs into a fluorescence reporter system that monitors 5’UTR-directed translation initiation (*26*). The 5’UTR drives translation of a destabilized GFP, while a destabilized mCherry under a minimal 5’UTR tracks global changes in gene expression and protein stability (**Fig. 3F**). We constructed stable DLD-1 cells expressing this reporter and subjected them to increasing doses of zotatifin over a time course. Zotatifin repressed translation initiation from the *CCND1* 5′UTR more strongly than from the *CCNB1* 5′UTR at every time point (**Fig. 3F**).

To determine which sequence features confer this difference, we examined the 5’UTR sequences for polypurine motifs (*27*). We identified six polypurine motifs in the *CCND1* 5’UTR and a single motif in the *CCNB1* 5’UTR. However, the relationship between polypurine content and the extent of translational repression by compounds that clamp eIF4A, including zotatifin, has not been defined. We therefore tested the requirement for these motifs directly. Purine to pyrimidine mutation of four of the six polypurine motifs in the *CCND1* 5′UTR (mutant 1) reduced zotatifin sensitivity, and mutation of all six (mutant 2) reduced it further, to near that of the *CCNB1* 5′UTR (**Fig. 3G**). These data indicate that zotatifin sensitivity scales with polypurine motif content. Conversely, introduction of three additional polypurine motifs into the CCNB1 5’UTR conferred zotatifin sensitivity in the fluorescence reporter system (**Fig. S3E**). These reciprocal experiments establish polypurine content as a quantitative determinant of sensitivity to eIF4A inhibition with zotatifin, setting the degree of repression like a rheostat rather than a switch. Mutation of all six motifs in the CCND1 5’UTR did not fully abolish sensitivity, indicating that additional sequence or structural features of the 5’UTR may also contribute (*12*). Together, these features determine which mRNAs escape eIF4A inhibition, explaining why a mitotic cyclin is translationally maintained while a G1 cyclin is not, and therefore why CRC cells become dependent on Cyclin B1 during eIF4A inhibition.

### CDK1-Cyclin B1 sustains DENR phosphorylation during zotatifin treatment

Cyclin B1 expression is maintained during zotatifin treatment and is required for CRC cell viability. Beyond *CCNB1* itself, mitosis-related genes were highly enriched in the zotatifin-sensitizing hits without being among the most depleted genes at baseline (**Fig. S4A**), suggesting that adaptation involves a coordinated mitotic translation program, not just a single transcript. During mitosis, transcription is largely silenced, forcing cells to rely on post-transcriptional control mechanisms (*28*). Global translation is also reduced during mitosis, yet a subset of mRNAs remains selectively translated through specialized initiation factors (*28–30*). In particular, the non-canonical initiation factor DENR complexes with MCTS1 to promote translation of genes encoding mitotic factors (*31*). Critically, CDK1 and CDK2 phosphorylate DENR at serine 73 during mitosis to promote faithful cell division (*31*). Therefore, we hypothesized that sustained CDK1-Cyclin B1 activity under zotatifin treatment maintains CRC cell viability by phosphorylating DENR.

First, we confirmed that CDK1 phosphorylates DENR in DLD-1 CRC cells. We synchronized DLD-1 cells by double thymidine block followed by nocodazole treatment. DENR phosphorylation at S73 accumulated during mitotic arrest and was substantially reduced when cells were released in the presence of the CDK1 inhibitor RO-3306 (**Fig. 4A**). Because Cyclin B1 and CDK1 protein levels were maintained during zotatifin treatment (**Figs. 3D, S2F**), we tested whether CDK1-Cyclin B1 activity toward DENR persisted. Zotatifin treatment maintained DENR S73 phosphorylation (**Fig. S4B**). However, depletion of Cyclin B1 concurrent with zotatifin treatment reduced DENR phosphorylation (**Fig. S4B**). To resolve DENR phosphorylation with greater sensitivity and specificity, we expressed HA-tagged wild-type or phospho-null (S73A) DENR in DLD-1 cells, immunoprecipitated the tagged protein, and blotted for phosphorylation of DENR. As we observed with the endogenous DENR protein, zotatifin treatment maintained DENR S73 phosphorylation, whereas combination with CDK1i greatly reduced phosphorylation with both acute and longer treatment (**Fig. 4B, S4C**). Absence of signal from the immunoprecipitated S73A protein confirmed the specificity of the pS73 antibody (**Fig. 4B**). Taken together, these data support a model in which Cyclin B1 protein expression is maintained under eIF4A inhibition, sustaining CDK1 phosphorylation of DENR.

**Figure 4.**
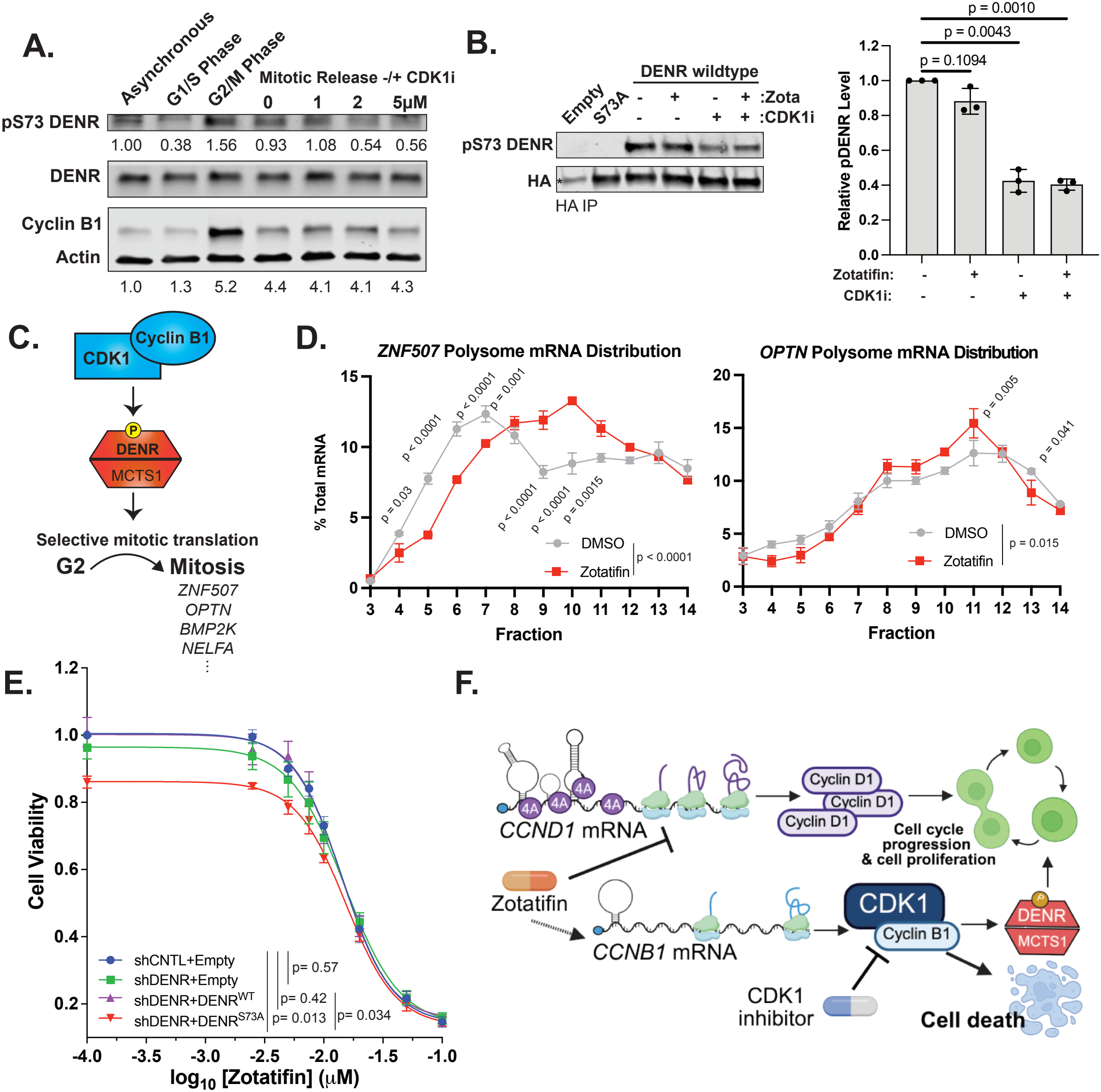
CDK1-Cyclin B1-dependent DENR phosphorylation sustains a mitotic translation program during zotatifin treatment. **(A)** Western blot and quantification of representative DLD-1 cells that were asynchronous, synchronized at G1/S with a double thymidine block (2 mM), arrested in G2/M with nocodazole (100 ng/mL), or released from nocodazole in the presence of the CDK1 inhibitor (CDK1i) RO-3306 (0 to 5 µM). **(B)** Representative western blot (left) and quantification (right) detecting phosphorylation of an HA-tagged DENR after HA immunoprecipitation from cells treated with the indicated compounds after 4 hours of treatment, zotatifin 20nM and CDK1i RO-3306 at 2μM. Quantification is normalized to HA signal for each sample. * = non-specific HA band in empty vector. Data are mean ± SD; one-way ANOVA, paired Fisher’s LSD test. **(C)** Schematic of signaling pathway. Genes listed are previously identified translation targets of DENR (*31*). **(D)** *ZNF507* and *OPTN* polysome distribution in DLD-1 cells untreated (DMSO) or 48 hours of zotatifin treatment (10nM). Data are the mean ± SEM; n = 3. 2-way ANOVA for overall p-values and Fisher’s LSD for the individual points; all significant points labeled. **(E)** Cell viability of DLD-1 cells with DENR depletion and rescue with empty vector, wild-type DENR or mutant DENR in combination with zotatifin treatment for 72 hours. Paired t-test of AUC. Data are the mean ± SEM; n =4. **(F)** Model illustrating the mechanism underlying the efficacy of combined zotatifin and CDK1-Cyclin B1 inhibition. Created in BioRender. Kovalski, J. (2026).

### DENR target translation persists under zotatifin and supports CRC viability

We then asked whether the sustained phosphorylation of DENR during zotatifin treatment influences the translation of its target mRNAs in mitosis (**Fig. 4C**). To highlight genes that are both under DENR translational control (*31*) and contribute to CRC cell adaptation, we intersected the CRISPRi genes that selectively sensitized DLD-1 cells to zotatifin with DENR translational target genes. Genes whose sgRNAs were significantly depleted in the zotatifin-treated samples and displayed decreased translation efficiency (TE) in ribosome profiling of DENR knockdown cells were selected for further analysis (**Fig. S4D**). Polysome profiling followed by qPCR showed that translation of DENR targets was maintained and, for certain genes such as *ZNF507* and *OPTN*, was significantly increased during zotatifin treatment (**Figs. 4D, S4E**). Therefore, sustained DENR phosphorylation during zotatifin treatment tracks with maintenance of its mitotic translation program.

Continued translation of mitotic mRNAs in the presence of zotatifin may be a key adaptive mechanism that enables CRC cell survival. To test whether phosphorylation of DENR at S73 is required for CRC cell fitness, we depleted endogenous DENR and reconstituted cells with wild-type or S73A DENR. While wild-type DENR cells displayed similar sensitivity to control, S73A cells were significantly more sensitive to zotatifin treatment (**Figs. 4E and S4F**). Expression of the S73A mutant DENR also reduced viability below that of DENR depletion alone, indicating that non-phosphorylatable DENR may act as a dominant negative, actively impeding the residual wild-type DENR. This result mirrors the enhanced potency of the zotatifin and CDK1 inhibitor combination (**Fig. 2D**), supporting a direct role for DENR phosphorylation downstream of CDK1-Cyclin B1. Together, these data support a model in which a CDK1-Cyclin B1-dependent DENR translation program enables CRC cells to maintain fitness when eIF4A is inhibited. Combined small-molecule targeting to overcome this adaptive translational rewiring offers a therapeutic strategy for advanced CRC (**Fig. 4F**).

## DISCUSSION

Here we use genome-wide CRISPRi screening to identify new drug combinations that increase the efficacy of the anti-translatome therapy zotatifin. This unbiased approach also uncovered a mechanism by which CRC cells adapt to eIF4A inhibition through selective rewiring of translation. We identified Cyclin B1, the activating subunit of the mitotic kinase CDK1, as a dependency that emerges under eIF4A inhibition, and disrupting either protein in the complex enhances zotatifin efficacy in CRC cells and tumors. *CCNB1* translation persists during treatment, and the resulting Cyclin B1 protein sustains CDK1-dependent phosphorylation of the non-canonical initiation factor DENR at S73. DENR in turn supports a broader mitotic translation program required for CRC fitness during zotatifin treatment. These data illustrate that cancer cells overcome a selective translational blockade by redistributing dependence onto the transcripts that escape inhibition, a property encoded in their 5′UTRs. This adaptable CRISPRi screening approach maps how cancer cells rewire translation under therapeutic pressure and illuminates the interplay between selective translational control pathways. Extending it to other translation-targeted agents and tumor types can reveal which adaptive programs are shared and which are context specific, and can nominate effective drug combinations.

Our results suggest that combining zotatifin with taxanes such as nab-paclitaxel, or with other anti-mitotic agents, could be an effective strategy that is readily testable with agents already in clinical use. This combination is further supported by work in HeLa cells showing that hippuristanol, which directly blocks the helicase function of eIF4A, accelerates death during Taxol-induced mitotic arrest but without a clear mechanism (*32*). Our work goes a step further by defining which mRNAs escape eIF4A inhibition and how their continued translation creates a mitotic dependency. In CRC cells, zotatifin creates a dependency on CDK1-Cyclin B1 such that adding a CDK1 inhibitor reduces viability at doses where either agent alone has limited effect. Because zotatifin is well tolerated (*11*) and exposes this mitotic liability on its own, it may permit lower doses of anti-mitotic agents. It may similarly widen the therapeutic window for CDK1 inhibition, allowing doses below those required to arrest mitosis in normal tissue. This argues for renewed efforts to develop more selective CDK1 inhibitors.

Some mRNAs contain short open reading frames upstream of the main coding sequence, termed uORFs (*5*). A ribosome that translates a uORF must resume scanning and initiate a second time to reach the main coding sequence, thereby regulating the production of the downstream protein. DENR-MCTS1 promotes re-initiation on mRNAs containing uORFs, a function that becomes disproportionately important in mitosis to produce the mitotic machinery (*31*). Mitotic cancer cells also redistribute ribosomes toward the 5’UTR and increase translation of thousands of uORFs (*33*). Increased uORF translation raises the demand for re-initiation, which may explain why DENR activity is a limiting factor for faithful completion of mitosis and cell fitness. Inhibitors that act by clamping eIF4A to the mRNA, like zotatifin, have been shown to redirect scanning ribosomes into upstream initiation (*27*). Together with our findings, this supports a model in which zotatifin and mitosis converge on a shared requirement for translation re-initiation, accounting for the increased dependency on CDK1-Cyclin B1 phosphorylation of DENR.

The repositioning of ribosomes to uORFs may also create an immunologic vulnerability. uORFs are translated into short peptides, which can be displayed on HLA class I molecules at the cell surface and recognized by T cells as tumor antigens (*33*). Translation-remodeling therapies may therefore convert an adaptive response into a target for immune recognition. Ribosome profiling during zotatifin treatment can determine whether uORF translation increases, and will also define the translational programs associated with the sensitizing and resistance genes identified in our CRISPRi screen. The screen hits extend beyond mitotic regulators to transcriptional machinery, endomembrane trafficking components, and RNA-binding and RNA modification factors, several of which have small-molecule inhibitors available and may represent distinct translational regulatory nodes. The therapeutic opportunity created by eIF4A inhibition may lie in forcing cancer cells into a restricted set of adaptive states that become therapeutically targetable liabilities.

Realizing the clinical potential of eIF4A inhibition in CRC will require biomarkers that identify patients most likely to respond. Our CRISPRi screen identified both sensitizing and resistance genes, although the present study focused on the sensitizing arm. Genes whose loss reduces zotatifin activity may, with validation, serve as biomarkers of intrinsic resistance and identify patients unlikely to benefit from eIF4A inhibition. A limitation of this study is that the clinical evidence is based on a small number of matched biopsies from non-colorectal tumors. Analysis of paired biopsies from patients with CRC receiving zotatifin will be needed to determine whether treatment increases Cyclin B1 expression and engages this mitotic translation program in human tumors. Nevertheless, the convergence of genetic, pharmacologic, and in vivo evidence supports this adaptive axis as a robust mechanism by which cancer cells maintain fitness during eIF4A inhibition. More broadly, therapies that target the translatome may create adaptive dependencies that can be anticipated and co-targeted, providing a framework for rational combination therapy.

## MATERIALS AND METHODS

### Ethical Regulations

This study was conducted in accordance with all relevant ethical regulations. The study procedures related to mouse handling, care and assessment were performed according to guidelines in the protocol approved by the University of California San Francisco (UCSF) Institutional Animal Care and Use Committee (AN195508). Reverse phase protein array data from matched pre-treatment and on-treatment tumor biopsies were generated as part of a clinical trial of zotatifin (NCT04092673). The trial was conducted under protocols approved by the institutional review board at each participating site, and all participants provided written informed consent. The authors received deidentified protein expression values with no patient identifiers or clinical annotation.

### Cell Lines

All cell lines were cultured at 37 °C with 5% CO2. Lenti-X 293T cells were cultured in Dulbecco’s modified eagle medium containing 10% fetal bovine serum and 1% penicillin–streptomycin. DLD-1 cells were cultured in RPMI-1640 medium containing 10% fetal bovine serum and 1% penicillin–streptomycin. HCT-116 cells were cultured in McCoy’s 5a Medium containing 10% fetal bovine serum and 1% penicillin–streptomycin. LoVo cells were cultured in F-12K Medium containing 10% fetal bovine serum and 1% penicillin–streptomycin.

The DLD-1 (CCL-221) and LoVo (CCL-229) cells lines were purchased authenticated from the American Type Culture Collection. Lenti-X 293T cells were purchased from Takara (catalogue number 632180). HCT-116 cells were a gift from F. McCormick lab. All cell lines were confirmed to be mycoplasma-free, using a MycoAlert mycoplasma detection kit (Lonza), bimonthly.

### Zotatifin CRISPRi Screen and Analysis

#### CRISPRi screen

The DLD-1 cell line constitutively expressing dCas9-KRAB (CRISPRi) was generated by lentiviral infection and sorting for the BFP positive population. CRISPRi function was confirmed prior to the screen.

For the CRISPRi screen, sgRNA library virus was generated from a commercially available human top-five guide whole-genome library (Addgene, catalogue number 83969). This virus was titrated on the DLD-1 colon cancer cell line, ensuring one guide per cell. Cells were infected with the appropriate amount of virus for 1,000× coverage of library. The medium was changed the next day and puromycin selection (1μg/mL) was initiated the subsequent day to ensure every cell expressed an sgRNA. After three days of puromycin selection, when the negative uninfected controls were dead, the medium was changed to regular medium. Following a 24 h recovery period without puromycin, all plates of cells were trypsinized, pooled and counted. Sufficient cells for 1,000x coverage were harvested for the T0 sample. Simultaneously, 1000x of cells were seeded into 15 cm plates and passaged as necessary. On the fifth day 1000x coverage of cells were treated with vehicle, DMSO, or 20nM zotatifin each. 24 hours later the treatment was removed and the cells were passaged as needed for 7 days and then harvested at 1000x coverage. The entire screen from library sgRNA infection, puromycin selection and zotatifin treatment were done in biological duplicate. Cell pellets at T0 and the final harvest time point were snap-frozen for library preparation.

#### Library preparation, sequencing and analysis

For library preparation, genomic DNA (gDNA) was isolated from all samples using the Macherey Nagel Nucleospin Blood XL kit. The gDNA was quantified for each sample and the same amount of gDNA was used for each set of replicate samples for the PCR amplification and Illumina barcoding. The following primers were used: Forward, AATGATACGGCGACCACCGAGATCTACACGATCGGAAGAGCACACGTCTGAACTCCAGTCACXXXXXXGCACAAAAGGAAACTCACCCT (X, index) and Universal Reverse, CAAGCAGAAGACGGCATACGAGATCGACTCGGTGCCACTTTTTC. PCR amplification with Q5 MasterMix (NEB) was conducted under the following conditions: 98 °C for 30 s, 22 cycles of 98 °C for 10 s and 65 °C for 75 s, and a final step of 65 °C for 5 min. All PCR reactions were pooled and 7.2% of the total reactions were cleaned up with SPRI Select beads with two-sided selection for a 270 bp target product size. The libraries were quantified and size-confirmed through BioAnalyzer HS DNA analysis. The libraries were pooled in equimolar ratios and sequenced on a HiSeq4000 system with a custom sequencing primer (GTGTGTTTTGAGACTATAAGTATCCCTTGGAGAACCACCTTGTTG) with 10% Phi-X spike-in.

The resulting data were analyzed with a publicly available state of the art workflow (https://github.com/mhorlbeck/ScreenProcessing). Briefly, the analysis pipeline maps the sgRNAs to the library of sgRNAs and counts the sgRNAs in the raw sequencing files. It then calculates the sgRNA-level and gene-level phenotypes and P values. Mann–Whitney P values are calculated by comparing the phenotypes of all gene-targeting sgRNAs to the negative control sgRNAs included in the library. The sequencing detected 18,904 of the 18,905 total genes. For this screen, T0 was compared to DMSO to detect genes that alter cell growth at baseline. Specifically, we excluded any genes with a DS score < −1.0, where DS = average phenotype score × [−log10(Mann–Whitney P)]. For candidate sensitizer genes to zotatifin, we filtered for genes with a zotatifin/DMSO DS < −1.0. For candidate genes that promote resistance to zotatifin, we filtered for genes with a zotatifin/DMSO DS > 0.5.

### Combination Drug Treatment

Colon cancer cells, DLD-1, LoVo or HCT-116, were seeded into 96 well plates at 2,000-5,000 cells per well. The following day the media was changed and the single or combination drug treatments were added. Zotatifin was provided by eFFECTOR Therapeutics, Inc. RO-3306 and T0070907 were purchased from Selleck Chemicals. WJ460 was purchased from Adooq Bioscience. BTB-1 was purchased from MedChemExpress. The drug and media were refreshed 48 hours later. After 72 hours of drug treatment, cell viability was measured using the CellTiter-Glo assay. The CellTiter-Glo assay (Promega) was performed following the manufacturer’s protocol; luminescence was measured using a Glomax plate reader (Promega). All wells were normalized to untreated control and triplicate wells were averaged to a single value, removing any outlier well.

### Animal studies

Six-week-old female Athymic nude mice (Hsd:Athymic Nude-Foxn1nu) were purchased from Envigo or Jackson Laboratory. Animal cohort numbers were chosen based on results from tumorigenesis pilot studies in mice. The animals were not involved in any previous procedures prior to subcutaneous tumor injection and animals were randomly assigned to experimental groups. The researchers were not blinded to the experimental group identity. Five mice were housed in a cage with autoclaved bedding, food and water. The housing room was maintained at 19.5–23.3 °C with 30–70% relative humidity and a 12 h:12 h light:dark cycle. All animals under assessment were weighed at least once a week to observe any changes indicative of poor health status.

DLD-1 cells (2 × 10^6^) were suspended in a 1:1 solution of PBS and Matrigel (BD Biosciences), and injected into the subcutaneous space of athymic nude mice. Once palpable, the tumors were measured using electronic calipers and the tumor volume was calculated using the formula (l / 2) × (w / 2) × (h/2) × (4/3) × π, where l, w and h are the length, width and height of the tumor, respectively. Once the tumors reached 100mm^3^, animals were randomized to treatment groups. Zotatifin dissolved in 5% dextrose was dosed intraperitoneally every 4 days at 0.3mg/kg or 1.0mg/kg as indicated. RO-3306 resuspended in 40% PEG300 + 5% Tween-80 + 51% saline was dosed intraperitoneally every other day at 4mg/kg. Tumor size and mouse weight were recorded every three days to evaluate changes and potential toxicity viewed by loss of weight or BCS < 2. No toxicity was observed throughout the study. The animals were euthanized before the maximum diameter of the tumor reached 20 mm or when mice showed early signs of being moribund, such as hunched posture or weight loss as dictated by the Institutional Animal Care and Use Committee protocol.

### Plasmids and viral transduction

All exogenous expression constructs were cloned into the LentiORF pLEX-MCS-IRES-puromycin vector (gift from the P. A. Khavari laboratory). The human DENR (MHS6278-202831379) cDNA sequence was obtained from Horizon Discovery Biosciences Ltd. Only the coding sequence was PCR amplified from the commercially obtained cDNA sequences for cloning into the exogenous expression constructs. The S73A mutation was introduced with site directed mutagenesis using the In-Fusion (Takara) kit. In-Fusion was used to insert DENR wild-type or the S73A mutant into the BamHI and XhoI sites.

The fluorescent 5’ untranslated region (UTR) translational reporter was based on a previously published reporter (Addgene Plasmid #229498). The *CCND1* and *CCNB1* wild-type and mutant sequences were purchased from Twist (**Table S1**). Finally, the 5′ UTR sequences and the destabilized GFP were cloned into the MluI restriction site using multi-piece In-Fusion cloning to ensure seamless insertion. All constructs were transformed into either laboratory-made DH5α or Stellar (Takara) competent bacteria. The polypurine motifs were identified with FIMO (*34*) using the position weight matrices from (*27*) at a p-value cutoff of 0.01. This threshold was chosen to capture weaker matches, given the low sequence complexity of polypurine motifs.

The pLKO.1-blast (Addgene, catalog number 26655) backbone was used for shRNA knockdown of *DENR*. For pLKO.1 shRNA hairpin cloning, sense and anti-sense insert oligonucleotides were annealed and ligated into the cut backbone at room temperature for at least 1 h using T4 DNA ligase. The EZ-Tet-pLKO-Blast (Addgene, Plasmid # 85973) backbone was used for doxycycline inducible shRNA knockdown of CCNB1. Cloning was done as described for pLKO. The hairpin sequences are listed in Table S2.

For both exogenous expression and shRNA lentiviral production, LentiX-293T cells were transfected with 9 μg lentiviral expression construct, 7 μg psPAX2 and 2.5 μg PMD2.G. Transfections were done in 10 cm plates using Lipofectamine 2000 (Life Technologies). Viral supernatant was collected at 48 and 72 h after transfection and concentrated using a Lenti-X concentrator (Takara). All cell lines were seeded into lentiviral-containing media and transduced overnight with 5 μg/mL polybrene, with a fresh medium change the next morning. The cells were selected using 1–5 μg/mL puromycin or blasticidin, approximately 36 h after initial infection. For the inducible shRNAs, the construct was induced with doxycycline (2 μg/mL).

### Flow Cytometry Analysis

For cell cycle analysis, DLD-1 cells were plated into 6-well or 6cm dishes. The cells were treated with 0, 10, or 20nM zotatifin for 48 hours. For FxCycle Violet Stain (Invitrogen, F10347) for DNA content, cells were stained per the manufacturer’s protocol. For PI staining for DNA content, cells were fixed with cold 70% ethanol for 30 minutes at 4C, ethanol was removed and the cell pellet was resuspended in PI diluted 1:100 in PBS. DNA content was analyzed via flow cytometry on the Attune system running the NxT software v.3.1.2 and quantified with FlowJo v10.10.2.

For Annexin V apoptosis analysis, cells containing the doxycycline inducible TetOn shCNTL or shCCNB1 were seeded into a 10cm plate and induced with 2 μg/mL doxycycline. After 48 hours, the cells were replated into a 6cm for zotatifin treatment and continued doxycycline treatment. Cells were treated with 0, 10 or 20nM zotatifin for 48 hours and then harvested by trypsinization. Approximately 20% of the cells were taken for APC-Annexin V staining per the manufacturer’s protocol (BioLegend, 640932) and the rest were saved for western blot analysis to check for Cyclin B1 depletion and zotatifin efficacy. APC-Annexin V signal was evaluated via flow cytometry on the Attune system running the NxT software v.3.1.2.

For the 5’UTR reporter assays, equal numbers of cells from each reporter line were seeded into 24 well plates. The following day the cells were treated with the indicated doses of zotatifin for 4, 8, or 16hrs. At the end point, cells were trypsinized, quenched with media and about two-thirds of the cells were transferred to a 96 well plate for analysis on the Attune system running the NxT software v.3.1.2. Flow Jo v.10.9.0 was used to gate and quantify the MFI of GFP and mCherry.

### Immunoblotting

For protein extraction, cells were lysed in 1×RIPA (50 mM Tris pH 8.0, 250 mM NaCl, 1% IGEPAL CA-630, 1 mM EDTA, 1% sodium deoxycholate and 0.1% SDS) with Complete mini protease inhibitor cocktail, EDTA-free (Millipore Sigma) and PhosStop phosphatase inhibitor cocktail (Millipore Sigma). The cells were placed on ice and allowed to lyse for at least 15 min, sonicated if needed and centrifuged at 16,000g for 15 min. The soluble fraction was removed and quantified using the Pierce BCA protein assay kit. The protein (15–30 μg) was loaded into Mini Protean TGX 4–15% gels (BioRad) and transferred to 0.45 μm pore-size nitrocellulose. The membranes were blocked with Odyssey blocking buffer (PBS) (LICOR) for at least 30 min at room temperature. Primary antibodies were added to 5% BSA in TBST (25 mM Tris pH 7.4, 150 mM NaCl, 6 mM KCl and 0.1% Tween-20) and incubated overnight with the membrane at 4 °C. Samples were incubated with loading control antibodies (anti-β-actin or anti-Gapdh) for 1 h at room temperature. The membranes were washed three times in TBST and incubated with LICOR secondary antibodies (1:15,000)—800CW goat anti-mouse IgG (H+L; LICOR, 926-32210), 800CW goat anti-rabbit IgG (H+L; LICOR, 926-32211), 680RD goat anti-mouse IgG (H+L; LICOR, 926-68070), donkey anti-guinea pig IgG (H+L; LICOR; 926-68077)—in TBST with 5% milk for 45 min at room temperature. The membranes were washed twice in TBST and once in PBS or TBS, and then scanned on the Odyssey CLx system or the Classic system with the Image Studio v.6.0 software. All quantification was done using the Image Studio software v.6.1.0.79.

The following antibodies were used at a dilution of 1:1000 (unless indicated otherwise): anti-β-actin (1:10,000; Millipore Sigma, A1978), HA tag (6E2, 2367, Cell Signaling), HA tag (C29F4, 3724, Cell Signaling), Cyclin B1 (12231, Cell Signaling), Cyclin D1 (55506, Cell Signaling), cdc2 (9116, Cell Signaling), GAPDH (1:3000, 5174, Cell Signaling), and the pS73 and total DENR antibodies were gifts from Aurelio Teleman lab.

### qPCR

RNA from cell lysates was isolated using RNeasy plus (Qiagen) according to the manufacturer’s instructions. Single-stranded cDNA was synthesized from 0.5–1.0 μg RNA using a High-capacity cDNA reverse transcription kit (Applied Biosystems). The cDNA samples were diluted 1:20 and 1–2 μl template was used in a PowerUP SYBR Green master mix reaction run on an QuantStudio 6 Flex real-time PCR system with Software v.13 (Applied Biosystems). The qPCR primer sequences are listed in Table S2.

### Patient Tumor Reverse Phase Protein Array

The reverse phase protein array analysis was conducted at The Functional Proteomics RPPA Core at the MD Anderson Cancer Center. Protein extracts were diluted 2-fold in five serial dilutions (undiluted to 1:16) and spotted onto nitrocellulose-coated slides. The protein of interest was detected by probing with a specific antibody, amplifying the signal via a tyramide amplification system, and visualized via DAB colorimetric reaction. Each slide was probed with one antibody. The detection system used was a GenPoint-based staining kit from Agilent. Digital images of slides were obtained by scanning on a Huron TissueScope scanner producing 16-bit TIFF files. Spot intensities from the TIFF files were determined via Array-Pro Analyzer software. Mean net intensities of spots from all samples were used for curve-fitting for each slide (RPPA Super Position and Concentration Evaluation, aka SPACE). Relative protein level for each sample was determined by converging its sample dilution series to one point (EC50) and interpolating in RPPASPACE. Samples were grouped by datasets into separate reports then normalized for loading. The graphed data was adjusted for batch effects by normalizing identical control samples in this set with an invariant control sample set and applying the adjustment to each corresponding data point and converted to linear values.

### Sucrose gradient fractionation and polysome profiling

DLD-1 cells were treated with vehicle (DMSO) or zotatifin for the indicated amount of time and concentration, targeting about 60–80% confluency at harvest. At harvest, all cells were treated with 0.1 mg/mL cycloheximide for 3 min at 37C, scraped into PBS with 0.1 mg/mL cycloheximide. All plates were pooled together, centrifuged at 300g for 3 min and snap frozen. The cell pellets were lysed in 250 μl lysis buffer (20 mM Tris pH 7.5, 150 mM NaCl, 5 mM MgCl2, 1 mM dithiothreitol (DTT), 1% Triton X-100, 0.1 mg/mL cycloheximide and 200 U/mL RNasin (Promega)). Nuclei and membrane debris were then removed through centrifuging at 15,000g for 10 min. Equal amounts of protein were loaded onto a sucrose gradient (10–50% sucrose (wt/vol) made with Gradient Master (BIOCOMP), 25 mM Tris pH 7.5, 25 mM NaCl, 5 mM MgCl2 and 1 mM DTT) and centrifuged in a SW40 or SW41 rotor (Beckman) for 2.5 h at 38,000 rpm (247,600g) and 4 °C. A Piston Gradient Fractionator (BIOCOMP) system was used to collect 14 fractions by density gradient fractionation.

For RNA distribution analysis, RNA was isolated from fractions 3–14 using TRIzol–chloroform. The samples were subjected to isopropanol precipitation (>2 h at −80 °C), followed by a 70% ethanol wash and then resuspended in water. The qPCR data were normalized to an FLuc RNA spike-in before RNA preparation. Statistical analyses were performed using a two-way ANOVA with uncorrected Fisher’s LSD test.

### Cell Cycle Synchronization

For S-phase synchronization, DLD-1 cells were seeded in the morning and put into the first thymidine block (2mM) in the afternoon. The following day the cells were released for 6 hours and then put into the second thymidine block overnight. For mitotic block, cells were placed in 100ng/mL nocodazole for 7 hours then released from block with RO-3306 at the indicated concentration for 30 minutes and harvested.

### HA tag immunoprecipitation

For 4-hour treatment, 2.5 million cells were seeded per plate 1 day before harvesting. For 48-hour treatment, 1 million cells were seeded per plate 3 days before harvesting. After treatment, cells were harvested in PBS and pelleted. Pellets were then resuspended in 300μl of mRIPA buffer with phosphatase and protease inhibitors as above in immunoblotting. Cells were lysed with water bath sonication (Diagenode Bioruptor 300) at medium intensity for 5 cycles of 30 seconds on 30 seconds off. Lysate was spun down at 15,000xg for 10 min at 4C and supernatant collected and quantified with BCA assay. 1μl HA tag magnetic beads (Thermo Scientific PI88836) were used for every 33μg of input lysate. HA beads were washed once with cold mRIPA and then incubated with the cell lysate rotating overnight at 4C. The next day the beads were washed 3 times with 300μl of cold mRIPA each for 5 minutes. Protein was eluted off the beads with 2x sample buffer (Bio-Rad 1610747) diluted with mRIPA shaking at 1000rpm for 8 minutes at 95C.

### DENR Cell Viability Experiments

DLD-1 colon cancer cells were infected with control or DENR knockdown hairpins in a 6cm dish. The following day the media was changed, and the cells were moved to a 10cm plate and allowed to grow out for 2 days. Subsequently, the cells were seeded into a 96 well plate (3,000 cells per well) in triplicate per condition. The next day, media containing the range of zotatifin dilutions was added and refreshed again 48 hours later. After 72 hours of drug treatment, cell viability was measured using the CellTiter-Glo assay, following the manufacturer’s protocol. Luminescence was read using a Biotek Synergy 2 plate reader.

### Statistics and reproducibility

Graphed data are expressed as the mean ± SEM unless indicated otherwise in the figure legends. The sample size (n) indicated in the figure legends represents biological replicates or experimental replicates as specified. No statistical methods were used to pre-determine sample sizes but our sample sizes are similar to those reported in previous publications. Data were excluded if they were clear outliers from the population. Except for mouse allocation to experimental groups for tumorigenesis studies, the experiments were not randomized. The investigators were not blinded to allocation during experiments and outcome assessment.

To compare RNA expression between colon cancer and normal colon, the UALCAN online tool was used. Gene ontology and other functional enrichment adjusted-P values were determined using the Fisher’s exact test with Bonferroni correction using Enrichr. Otherwise, the statistical analyses described in each figure legend were performed using GraphPad Prism 11. P values are indicated in each figure panel or legend. All the experimental findings were reliably reproduced as validated by at least three independent biological replicates. The two-tailed t-test was used when comparing two groups, paired or unpaired as indicated. Cyclin B1 protein abundance in normal colon versus colon adenocarcinoma was compared with a two-tailed Mann-Whitney test, as these data were not normally distributed. For comparing multiple groups for polysome profiling qPCR and cell cycle analysis, a two-way ANOVA with uncorrected Fisher’s LSD test was used. Alternatively, for comparing multiple groups an ordinary one-way ANOVA with the indicated post-hoc test was used. This was dependent on the interdependency of the groups or timepoints being compared.

## ACKNOWLEDGMENTS

The authors would like to thank Andy Langen and Katherine von Germeten for contributing experimental reagents and running preliminary studies. We thank Dr. Aurelio Teleman’s lab for generously sharing the total and phospho-S73 DENR antibodies.

## AUTHOR CONTRIBUTIONS

Conceptualization: J.R.K, D.R. Methodology: J.R.K, L.B.N, G.S. Investigation: J.R.K, L.B.N, G.S., T.K., S.T.W. Visualization: J.R.K, L.B.N. Supervision: J.R.K., S.T.W., K.R., D.R. Writing—original draft: J.R.K, D.R. Writing—review & editing: J.R.K, L.B.N, D.R.

## DATA, CODE, AND MATERIALS AVAILABILITY

TCGA RNA expression of CRC and normal tissue comparison was retrieved using the UALCAN online tool (https://ualcan.path.uab.edu/analysis-prot.html). CPTAC normal and colon cancer protein expression data were downloaded from LinkedOmicsKB (https://kb.linkedomics.org/download). The complete CRISPRi screen output will be made available upon journal publication. All other data and code needed to evaluate and reproduce the results in the paper are present in the paper, the Supplementary Materials, or are available from the corresponding authors on reasonable request.

## SUPPLEMENTARY FIGURE AND TABLE LEGENDS

**Figure S1. Determination of CRISPRi screen conditions and further characterization of candidate hits with zotatifin (with Fig. 1). (A)** Tumor volumes of xenografts of DLD-1 colon cancer cells treated with vehicle or zotatifin. Zotatifin was dosed at 0.3 or 1.0 mg/kg; n = 7 mice per group (mice dosed at 0.3 and 1.0 mg/kg were pooled as neither dose altered tumor growth); 2-way ANOVA. **(B)** DLD-1 cell viability at the indicated day after a 24hr pulse with zotatifin. The dashed line at 20nM, which was used for the screen. **(C)** Cellular component gene ontology enrichment for the genes that promote resistance to zotatifin. **(D)** LoVo colon cancer cells treated with combinations of zotatifin and small-molecule inhibitors of sensitizer genes from the CRISPRi screen. BTB-1 n=7, T0070907 n=9, WJ460 n=7. **(E)** HCT-116 colon cancer cells treated with combinations of zotatifin and small-molecule inhibitors of sensitizer genes from the CRISPRi screen. BTB-1 n=8, T0070907 n=4, WJ460 n=5. In (D) and (E), data are mean ± SEM with paired t-test of area under the curve (AUC) values.

**Figure S2. Cyclin B1 expression in human CRC and knockdown validation (with Fig. 2). (A)** Representative cell cycle distribution of DLD-1 cells treated with 0, 10, 20nM zotatifin for 48 hours, stained with FxCycle Violet and **(B)** quantification of analyses with both FxCycle Violet and PI staining for DNA content. Data are mean ± SD, n=4. Two-way ANOVA, uncorrected Fisher’s LSD, all p-values > 0.98. **(C)** Levels of *CCNB1* mRNA expression in normal colon tissue and primary colorectal tumor tissue (TCGA). Normal colon: maximum, 59.214; upper quartile, 38.125; median, 29.158; lower quartile, 20.331; and minimum, 6.553. Primary tumor: maximum, 186.213; upper quartile, 105.186; median, 78.427; lower quartile, 57.685; and minimum, 14.755. Unpaired two sample t-test. **(D)** Protein expression of Cyclin B1 in normal colon versus colon adenocarcinoma tissues from the CPTAC dataset (*7*). Mann-Whitney test, two-tailed. The dotted lines are the upper and lower quartiles, respectively, and the middle line is the median. **(E)** Representative western blot of Cyclin B1 and Cyclin D1 protein expression in the Annexin V staining apoptosis experiments in Fig. 2C. **(F)** Representative protein level of CDK1 after 24 hour (20nM) or 48 hour (10nM) zotatifin treatment. All representative data are from at least three experiments.

**Figure S3. Zotatifin impacts the translation of specific mRNAs (with Fig. 3). (A)** Representative polysome profiles of DLD-1 cells treated with vehicle (DMSO) or zotatifin at the indicated time point (24hr 20nM; 48hr 10nM zotatifin). **(B)** *CCND1* and *GAPDH* mRNA polysome distribution, determined through qPCR analysis, following 10–50% sucrose gradient fractionation of DLD-1 cells untreated (DMSO) or zotatifin treatment as indicated. Data are the mean ± SEM; n = 3. **(C)** Total RNA quantification and representative protein levels and quantification of 24hr polysome samples. Data are the mean ± SD. Paired t-tests. **(D)** *CCNB1* mRNA polysome distribution comparing control DMSO or zotatifin (24hr, 20nM) DLD-1 cells. **(E)** Translation initiation reporter GFP/mCherry ratio at 4 hours of treatment comparing CCNB1 wild-type and a CCNB1 5’UTR where polypurines motifs have been added as shown in the schematic. Data are mean ± SD; n=10. 2-way ANOVA for overall p-values in (B), (D), and (E).

**Figure S4. DENR phosphorylation and target translation during zotatifin treatment in CRC cells (with Fig. 4). (A)** Whole-genome CRISPRi screen to identify genes that sensitize or cause resistance to zotatifin in DLD-1 cells. Genes ranked as significant sensitizers to zotatifin and related to mitosis highlighted in the purple. **(B)** Representative western blot showing the individual and combined impact of CCNB1 depletion and zotatifin treatment on phosphorylation of endogenous DENR, 48 hours zotatifin treatment + = 10nM and ++ = 20nM. **(C)** Representative western blot detecting phosphorylation of an HA-tagged DENR after HA immunoprecipitation from cells treated with the indicated compounds after 48 hours of treatment, zotatifin 20nM and CDK1i RO-3306 2μM. * = non-specific HA band in empty vector. **(D)** Heatmap showing the top genes that are both selectively depleted with the zotatifin treatment in the CRISPRi screen and mitotic translation targets of DENR (*31*). Gene names in blue are examined in this study. DS = discrimination score. **(E)** *BMP2K, NELFA* and *CAMLG* polysome distribution in DLD-1 cells untreated (DMSO) or 48 hours of zotatifin treatment (10nM). Data are the mean ± SEM; n = 3. 2-way ANOVA for overall p-values and Fisher’s LSD for the individual points; all significant points labeled. **(F)** Representative western blot showing DENR protein depletion and exogenous HA tagged rescue for the cell titer glo experiments in Fig. 4E.

**Table S1. List of 5’UTR wild-type and mutant sequences used in reporter assays. Related to Methods.**

**Table S2. List of Oligonucleotide sequences used in this study. Related to Methods.**

