## Supplementary figures and images for "Blocking oncogenic protein synthesis creates an adaptive dependency on mitotic translation"

### Supplementary Figures

#### FIGURE S1

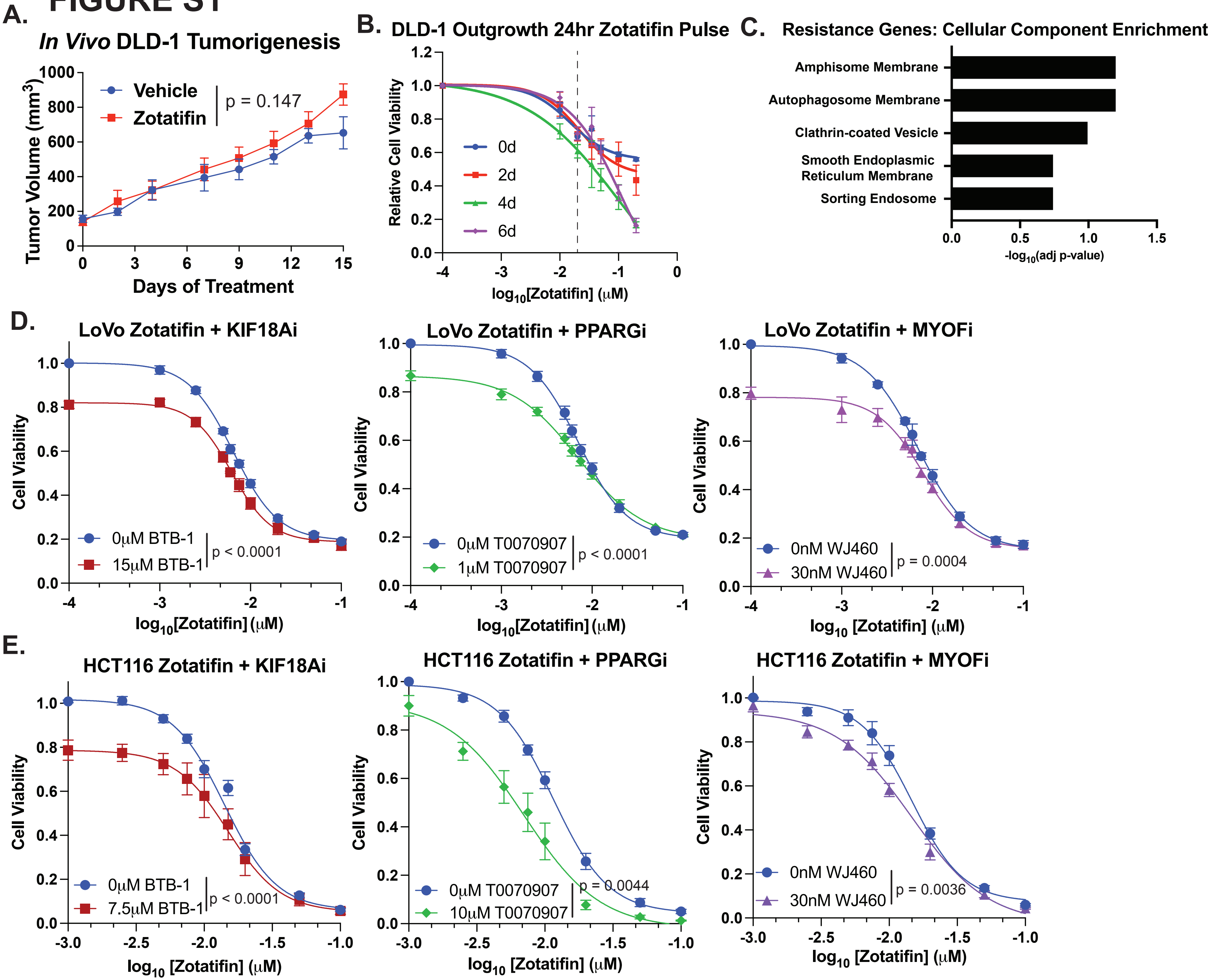


A.
In Vivo DLD-1 Tumorigenesis
Tumor Volume (mm$^3$)
1000
800
600
400
200
0
Vehicle
Zotatifin
p = 0.147
0 3 6 9 12 15
Days of Treatment

B.
DLD-1 Outgrowth 24hr Zotatifin Pulse
Relative Cell Viability
1.2
1.0
0.8
0.6
0.4
0.2
0.0
0d
2d
4d
6d
-4 -3 -2 -1 0
$log_{10}$[Zotatifin] (μM)

C.
Resistance Genes: Cellular Component Enrichment
Amphisome Membrane
Autophagosome Membrane
Clathrin-coated Vesicle
Smooth Endoplasmic Reticulum Membrane
Sorting Endosome
0.0 0.5 1.0 1.5
$-log_{10}$(adj p-value)

D.
LoVo Zotatifin + KIF18Ai
Cell Viability
1.0
0.8
0.6
0.4
0.2
0.0
0μM BTB-1
15μM BTB-1
p < 0.0001
-4 -3 -2 -1
$log_{10}$[Zotatifin] (μM)

LoVo Zotatifin + PPARGi
Cell Viability
1.0
0.8
0.6
0.4
0.2
0.0
0μM T0070907
1μM T0070907
p < 0.0001
-4 -3 -2 -1
$log_{10}$[Zotatifin] (μM)

LoVo Zotatifin + MYOFi
Cell Viability
1.0
0.8
0.6
0.4
0.2
0.0
0nM WJ460
30nM WJ460
p = 0.0004
-4 -3 -2 -1
$log_{10}$ [Zotatifin] (μM)

E.
HCT116 Zotatifin + KIF18Ai
Cell Viability
1.0
0.8
0.6
0.4
0.2
0.0
0μM BTB-1
7.5μM BTB-1
p < 0.0001
-3.0 -2.5 -2.0 -1.5 -1.0
$log_{10}$ [Zotatifin] (μM)

HCT116 Zotatifin + PPARGi
Cell Viability
1.0
0.8
0.6
0.4
0.2
0.0
0μM T0070907
10μM T0070907
p = 0.0044
-3.0 -2.5 -2.0 -1.5 -1.0
$log_{10}$ [Zotatifin] (μM)

HCT116 Zotatifin + MYOFi
Cell Viability
1.0
0.8
0.6
0.4
0.2
0.0
0nM WJ460
30nM WJ460
p = 0.0036
-3.0 -2.5 -2.0 -1.5 -1.0
$log_{10}$ [Zotatifin] (μM)

#### FIGURE S2

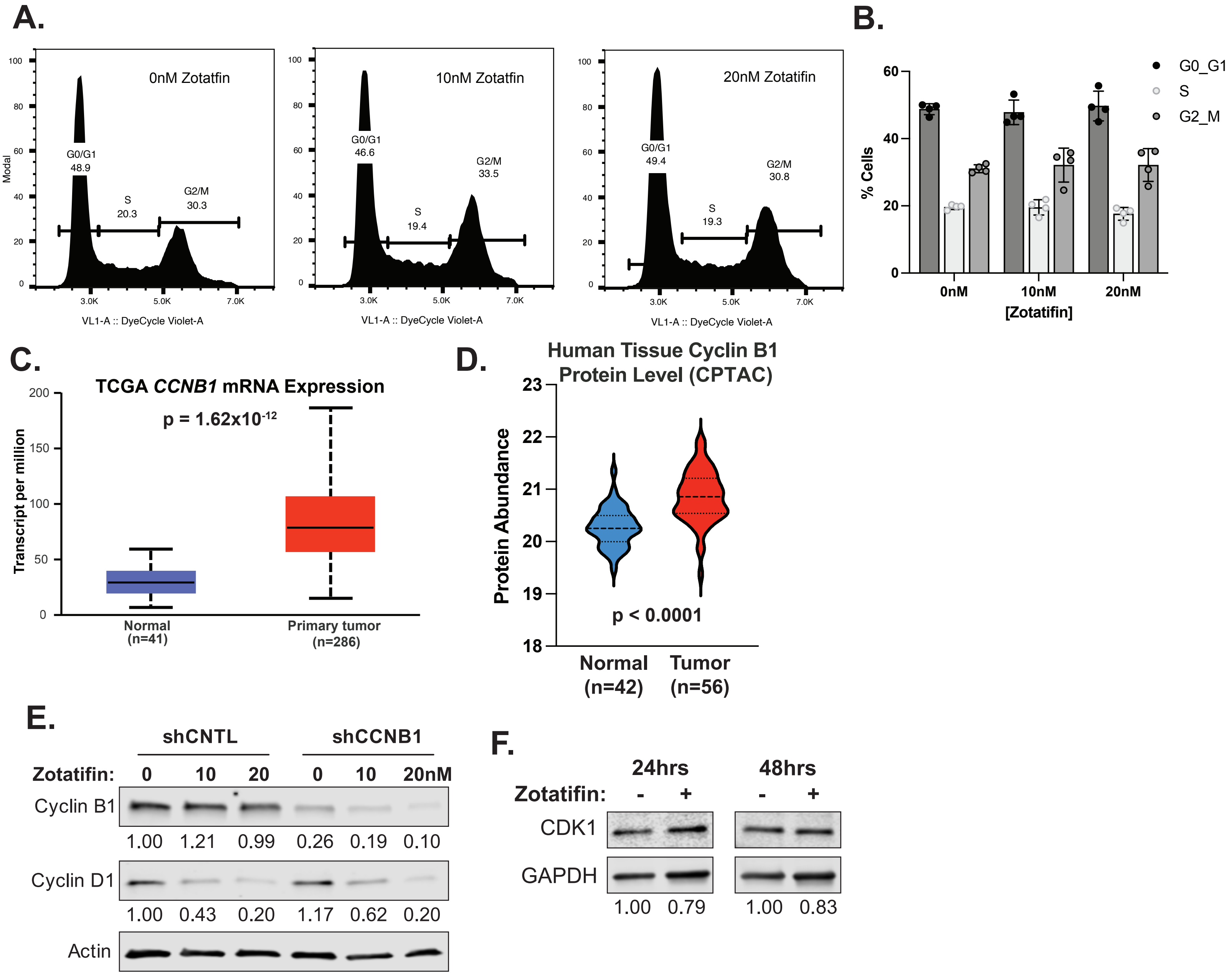


A.
0nM Zotatfin
G0/G1 48.9
S 20.3
G2/M 30.3
Modal
0 20 40 60 80 100
3.0K 5.0K 7.0K
VL1-A :: DyeCycle Violet-A
10nM Zotatfin
G0/G1 46.6
S 19.4
G2/M 33.5
0 20 40 60 80 100
3.0K 5.0K 7.0K
VL1-A :: DyeCycle Violet-A
20nM Zotatifin
G0/G1 49.4
S 19.3
G2/M 30.8
0 20 40 60 80 100
3.0K 5.0K 7.0K
VL1-A :: DyeCycle Violet-A
B.
% Cells
0 20 40 60
0nM 10nM 20nM
[Zotatifin]
G0_G1
S
G2_M
C.
TCGA *CCNB1* mRNA Expression
$p = 1.62x10^{-12}$
Transcript per million
0 50 100 150 200
Normal (n=41)
Primary tumor (n=286)
D.
Human Tissue Cyclin B1 Protein Level (CPTAC)
Protein Abundance
18 19 20 21 22 23
$p < 0.0001$
Normal (n=42)
Tumor (n=56)
E.
shCNTL shCCNB1
Zotatifin: 0 10 20 0 10 20nM
Cyclin B1
1.00 1.21 0.99 0.26 0.19 0.10
Cyclin D1
1.00 0.43 0.20 1.17 0.62 0.20
Actin
F.
24hrs 48hrs
Zotatifin: - + - +
CDK1
GAPDH
1.00 0.79 1.00 0.83

#### FIGURE S3

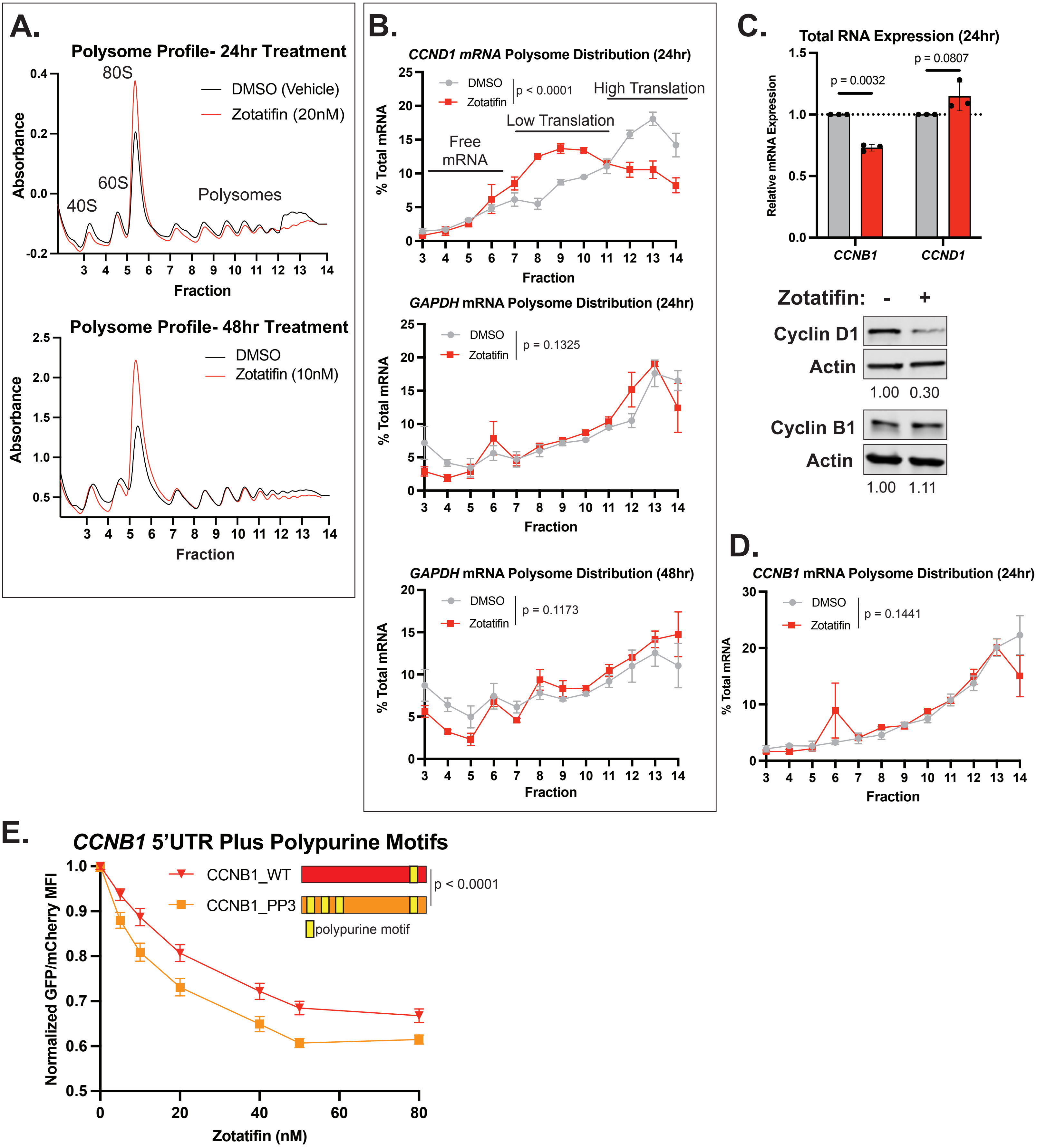


A.
Polysome Profile- 24hr Treatment
Absorbance
0.4
0.2
0.0
-0.2
40S
60S
80S
Polysomes
DMSO (Vehicle)
Zotatifin (20nM)
3 4 5 6 7 8 9 10 11 12 13 14
Fraction
Polysome Profile- 48hr Treatment
Absorbance
2.5
2.0
1.5
1.0
0.5
DMSO
Zotatifin (10nM)
3 4 5 6 7 8 9 10 11 12 13 14
Fraction
B.
CCND1 mRNA Polysome Distribution (24hr)
% Total mRNA
25
20
15
10
5
0
DMSO
Zotatifin
p < 0.0001
Free mRNA
Low Translation
High Translation
3 4 5 6 7 8 9 10 11 12 13 14
Fraction
GAPDH mRNA Polysome Distribution (24hr)
% Total mRNA
25
20
15
10
5
0
DMSO
Zotatifin
p = 0.1325
3 4 5 6 7 8 9 10 11 12 13 14
Fraction
GAPDH mRNA Polysome Distribution (48hr)
% Total mRNA
20
15
10
5
0
DMSO
Zotatifin
p = 0.1173
3 4 5 6 7 8 9 10 11 12 13 14
Fraction
C.
Total RNA Expression (24hr)
Relative mRNA Expression
1.5
1.0
0.5
0.0
p = 0.0032
p = 0.0807
CCNB1
CCND1
Zotatifin: - +
Cyclin D1
Actin
1.00 0.30
Cyclin B1
Actin
1.00 1.11
D.
CCNB1 mRNA Polysome Distribution (24hr)
% Total mRNA
30
20
10
0
DMSO
Zotatifin
p = 0.1441
3 4 5 6 7 8 9 10 11 12 13 14
Fraction
E.
CCNB1 5’UTR Plus Polypurine Motifs
Normalized GFP/mCherry MFI
1.0
0.9
0.8
0.7
0.6
0.5
CCNB1_WT
CCNB1_PP3
polypurine motif
p < 0.0001
0 20 40 60 80
Zotatifin (nM)

#### FIGURE S4

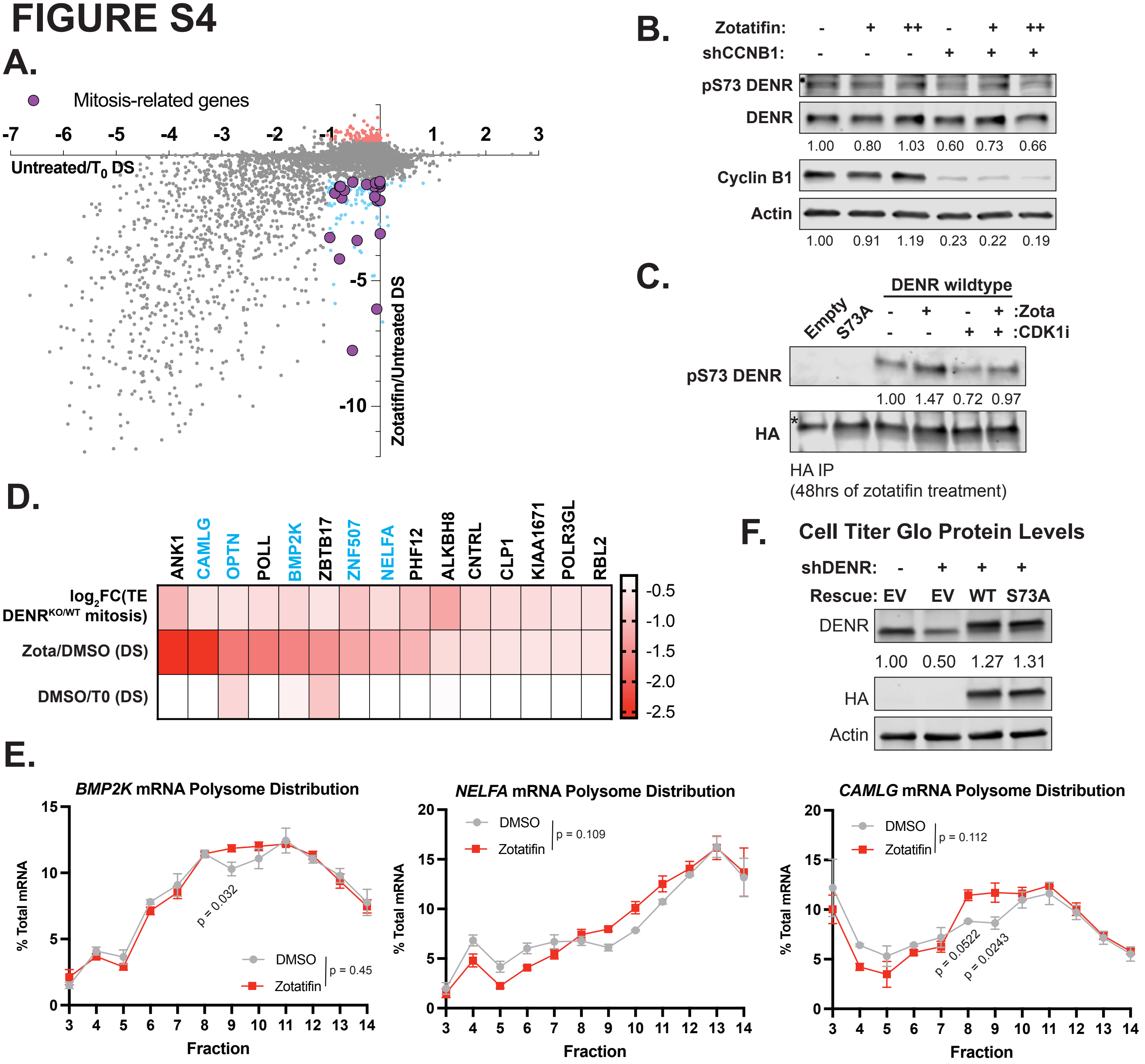


A.
Mitosis-related genes
-7 -6 -5 -4 -3 -2 -1 1 2 3
Untreated/$T_0$ DS
-5
-10
Zotatifin/Untreated DS

B.
Zotatifin: - + ++ - + ++
shCCNB1: - - - + + +
pS73 DENR
DENR
1.00 0.80 1.03 0.60 0.73 0.66
Cyclin B1
Actin
1.00 0.91 1.19 0.23 0.22 0.19

C.
DENR wildtype
Empty
S73A
- + - + :Zota
- - + + :CDK1i
pS73 DENR
1.00 1.47 0.72 0.97
*
HA
HA IP
(48hrs of zotatifin treatment)

D.
ANK1
CAMLG
OPTN
POLL
BMP2K
ZBTB17
ZNF507
NELFA
PHF12
ALKBH8
CNTRL
CLP1
KIAA1671
POLR3GL
RBL2
$log_2$FC(TE $DENR^{KO/WT}$ mitosis)
Zota/DMSO (DS)
DMSO/T0 (DS)
-0.5
-1.0
-1.5
-2.0
-2.5

E.
BMP2K mRNA Polysome Distribution
% Total mRNA
0 5 10 15
3 4 5 6 7 8 9 10 11 12 13 14
Fraction
DMSO
Zotatifin
p = 0.45
p = 0.032

NELFA mRNA Polysome Distribution
% Total mRNA
0 5 10 15 20
3 4 5 6 7 8 9 10 11 12 13 14
Fraction
DMSO
Zotatifin
p = 0.109

CAMLG mRNA Polysome Distribution
% Total mRNA
0 5 10 15 20
3 4 5 6 7 8 9 10 11 12 13 14
Fraction
DMSO
Zotatifin
p = 0.112
p = 0.0522
p = 0.0243

F.
Cell Titer Glo Protein Levels
shDENR: - + + +
Rescue: EV EV WT S73A
DENR
1.00 0.50 1.27 1.31
HA
Actin
